# Opaganib engages N-Myc in neuroblastoma and enhances immunogenic anti-tumor responses

**DOI:** 10.64898/2026.12.17.774888

**Authors:** Muhammad Younis, Mohammad Haque, Thussenthan Walter-Angelo, Staci N. Keller, Arthur Berg, Meenakshi Shukla, Harrison Laukhuff, Franklin Back, Anna Borne, Elizabeth Wert, John Flanagan, A. McCauley Massie, Vladimir S. Spiegelman, Hong-Gang Wang, Jacqueline Kraveka, Lynn W. Maines, Charles D. Smith, Rakesh K. Jain, Giselle L. Saulnier-Sholler, Jeremy A. Hengst

## Abstract

MYCN amplification is observed in approximately 25% of all pediatric neuroblastomas (NB) and is associated with a poor prognosis. Despite efforts to directly target this oncogenic protein, N-Myc remains essentially “undruggable” due to its inherently disordered nature. Early studies of the sphingolipid metabolic modulator, opaganib (OPA), revealed that it decreased C-Myc and N-Myc and demonstrated therapeutic potential as a single agent in Myc-driven cancers including high-risk neuroblastoma (HRNB). To better understand these results, we examined the effects of OPA directly on N-Myc protein. Using a direct target engagement assay (Cellular Thermal Shift Assay, CETSA) we demonstrate that OPA rapidly and directly binds to and destabilizes N-Myc protein in whole cells. This loss of N-Myc leads to a collapse of the MYCN-driven oncogenic program in HRNB cell lines and may increase sensitivity to chemotherapy. We have previously shown that OPA induces immunogenic cell death (ICD) through modulation of sphingolipid metabolites. We therefore tested the efficacy of a combination of OPA with two other ICD inducers, oxaliplatin and doxorubicin, which have been used as salvage therapies for relapsed NB. The combination of agents significantly reduced tumor volumes in immunocompetent mouse models relative to either therapy alone. The combination of agents also enhanced overall survival and immune cell infiltration into the tumor-microenvironment consistent with induction of ICD. Together, these findings provide a strong mechanistic rationale for clinical evaluation of OPA in combination with oxaliplatin and doxorubicin in relapsed/refractory NB patients.

## INTRODUCTION

Approximately 15% of all pediatric cancer deaths are attributable to high-risk neuroblastoma (HRNB) which has a five-year EFS and OS of ∼51% and ∼63%, respectively^1^. Relapsed HRNB patients receive salvage therapies to extend survival, but duration of response is limited. According to the current International Neuroblastoma Risk Group criteria, MYCN amplification is sufficient for HRNB classification^2^. As an oncogenic transcription factor, MYCN drives an aberrant transcriptional program that results in up-regulation of downstream genes including ornithine decarboxylase 1 (ODC1) and anaplastic lymphoma kinase (ALK)^3^. Given the significance of MYCN amplification as an oncogenic driver of HRNB, targeting its protein product, N-Myc, may block oncogenic reprogramming mediated by its downstream effectors. Targeting N-Myc has proven challenging due to the inherent difficulty of targeting intrinsically disordered proteins (IDPs) such as transcription factors. To date, therapeutic strategies targeting downstream oncogenes such as ODC1 (DFMO) and ALK (lorlatinib, crizotinib) have transitioned to clinical use.

To expedite the development of new strategies for MYCN-driven HRNB, it would be preferable to optimize agents that are in current clinical use. For example, oxaliplatin (OXA) and doxorubicin (DOX) have been employed as salvage/rescue therapies in HRNB. Although the salvage therapy regimen of irinotecan and temozolomide (IT) is more commonly employed, OXA and DOX (unlike IT therapy) can elicit a unique form of programmed cell death termed immunogenic cell death or ICD^4–6^.

The classical view of cytotoxic chemotherapies has been that they induce apoptosis, a non-immune mediated form of cell death. In addition to apoptosis, studies have demonstrated that OXA and DOX also induce ICD by stimulating the cancer cells to express and/or release a cohort of adjuvants, termed damage-associated molecular patterns (DAMPs). DAMPs activate the adaptive immune system^7^. Secretion or surface exposure of DAMPs facilitate phagocytosis of dying cancer cells by dendritic cells, promote antigen processing/priming of naïve T cells and stimulate the immune system to mount an attack on the cancer cells (immunogenicity)^8–10^. However, there are only a few studies to support the use of OXA and DOX in NB and, to date, no studies have examined the addition of targeted therapies to enhance their efficacy^11^. One such candidate, opaganib (OPA), an orally available small molecule sphingolipid modulator undergoing clinical trials in adult cancer patients, has been studied in models of NB^12,13^.

Sphingolipids are key regulators of cancer cell fate determined by the relative intracellular balance between the pro-apoptotic ceramide (Cer) and pro-mitogenic sphingosine-1-phosphate (S1P). Sphingosine kinase 1 and 2 (SphK1 and SphK2) drive the production of S1P at the expense of Cer tipping the balance toward increased proliferation of NB cell lines^14^. Additionally, DOX has been shown to induce conversion of Cer to S1P through up-regulation of the SphKs leading to DOX resistance^15^. Conversely, inhibition of the SphKs resensitizes cells to DOX^16–19^. Studies have also shown that the SphKs regulate the sensitivity of cells to OXA^20^.

We have shown that SphK inhibition enhances DAMP production in response to low doses of a DOX-related anthracycline (mitoxantrone)^21^. We have also shown that S1P is a critical regulator of ER stress pathways that lead to ICD and that Cer is required for translocation of DAMPs to the plasma membrane^22,23^. We hypothesize that addition of OPA to OXA+DOX will improve therapeutic responses in patients with NB.

OPA, which modulates SphK2, dihydroceramide desaturase (DES1) and glucosylceramide synthase (GCS) activity, has been shown to induce ICD in a syngeneic Neuro-2a (single-copy MYCN) mouse model of NB. It has also shown efficacy in NB models in combination with IT therapy or immune checkpoint inhibitors^12,13^. Mechanistically, Maines et al. demonstrated that OPA decreased levels of C- and N-Myc in NB cell lines, and induced cell death in MYCN-amplified and non-amplified NB cell lines^13^. Similar effects were reported in B-cell lineage acute lymphoid leukemia (B-ALL) and multiple myeloma where OPA was shown to down-regulate C-Myc expression^24,25^. OPA has also been shown to unleash antitumor immunity and improve survival of mice with Group 3 Medulloblastoma – alone and enhance the outcome of low-dose fractionated radiation therapy^26^.

Herein, we examined the effects of OPA on N-Myc expression in multiple NB cell lines with MYCN amplification and determined the effects of a combination strategy inducing ICD in an immunocompetent mouse model. Our results demonstrate that OPA directly interacts with and destabilizes N-Myc protein, leading to the degradation of the N-Myc in HRNB. In-vivo, OPA combined with OXA + DOX significantly reduced the growth of MYCN-amplified tumors and significantly extended survival relative to either treatment arm alone.

## MATERIALS AND METHODS

### Materials

Opaganib (GMP-grade) was synthesized according to French et al.^27^ and was provided by RedHill Biopharma LTD (for in vitro studies) and Apogee Biotechnology Corporation (for in vivo studies). Male C57BL/6J mice (9-week-old) were purchased from Jackson Laboratories (Bar Harbor, ME). Geltrex was purchased from ThermoFisher Scientific (Waltham, MA). Oxaliplatin (HY-17371) and SLM6031434 (HY-120268) were from MedChemExpress (Monmouth Junction, NJ). Doxorubicin (D1515) was purchased from Sigma-Aldrich (Burlington, MA). SKI-II (S7176) and MG-132 (S2619) were purchased from Selleckchem (Houston, TX). Antibodies to N-Myc (9405), ALK (3633), Actin (4967), and GAPDH (5174) were purchased from Cell Signaling Tech (Beverly, MA). Antibodies against Sphingosine Kinase 2 (17096-1) were purchased from Proteintech (Rosemont, IL).

### Cell Culture

The MYCN amplified neuroblastoma cell lines SK-N-BE2c (CRL-2271) and SK-N-DZ (CRL-2149) were purchased from ATCC. Cells were cultured in RPMI-1640 media (Gibco; Brooklyn, NY) supplemented with 10% FBS (S11150, GeminiBio; Sacramento, CA) and antibiotic/antimycotic (Gibco; Brooklyn, NY). Cells were maintained at 37°C in a humidified environment with 5% CO_2_. Cell viability was determined using Cell Titer GLO 2.0 reagent (Promega; Madison, WI) per the manufacturer’s directions. IC_50_ determinations were performed in 96 well culture plates with 5,000 cells per well after 72h of drug exposure. Cell viability data were normalized and analyzed by non-linear regression analysis using GraphPad Prism (11.1.0 (224)).

### Cell Lysate preparation and western blot analysis

Whole cell lysates were prepared from 10cm^2^ cell culture dishes containing approximately 2.0 x 10^6^ NB cells exposed to treatments as indicated in the figure legends. Media was removed and detached cells were collected by centrifugation at 300xg for 5 minutes. Attached cells were washed with 1xPBS and this wash was used subsequently to wash the detached cells after media aspiration. Cells were again collected by centrifugation, and the PBS wash was aspirated. Lysates were prepared in 1x RIPA buffer (9806S Cell Signaling Tech, Beverly MA), with phosphatase inhibitor cocktail and proteinase inhibitor tablets (11836170001 Roche; Indianapolis, IN). Lysates were collected by scraping and treated with Universal Nuclease for Cell Lysis (88702 Pierce, Waltham MA) for 30 minutes on ice. Cell debris was removed by centrifugation at 17,200*xg* for 15min at 4°C and protein concentrations were determined by BCA assay (23225 Pierce, Waltham MA). Equal amounts of total protein lysate were separated by electrophoresis through 4-12% gradient NuPAGE Bis-Tris gels (NP0335BOX Invitrogen) using 1xMOPS buffer and transferred to PVDF membrane (1620261 Bio-Rad; Hercules, CA) for western blot analysis. Protein bands were detected using SuperSignal Femto Reagent (35080 Pierce, Waltham MA) on an Azure Biosystems 500 Imaging System.

### CETSA, Isothermal Dose Response Fingerprint (ITDRF) and Time Course of Target Engagement (TCTE) Assays

In all experiments NB cells were pretreated with 10 µM MG-132 to inhibit the proteasome for 2 h prior to treatment with OPA. For CETSA and ITDRF assays, lysates were collected and prepared after 1h of OPA treatment as described previously^28^. For TCTE experiments, cells were treated with OPA for the indicated times and lysates were prepared essentially as described for ITDRF assays. Temperature gradients for CETSA are described in Figure 2, ITDRF and TCTE experiments were conducted at 37°C.

### RNA-seq analysis

BE2c cells (5 × 10⁶) were treated with 40 µM OPA or vehicle for 24 h (n = 3 per group). Total RNA was extracted with the RNeasy Mini Kit (74104 Qiagen) with on-column DNase I digestion and integrity (RIN > 9) confirmed by Agilent 4200 TapeStation. Poly(A)⁺ RNA was isolated (Dynabeads, Invitrogen) and 300 ng used for library preparation (SQK-RNA004, Oxford Nanopore Technologies, Oxford, UK). Libraries were sequenced on FLO-PRO004RA flow cells on a PromethION 24 and basecalled with Dorado (rna004_130bps_sup@v5.1.0); reads at Q ≥ 10 were retained. Reads were aligned to GRCh38.p14 with minimap2 v2.26 in spliced long-read mode and quantified with featureCounts (Subread v2.1.1) against the matching RefSeq annotation, yielding 12.9 – 42.5 million assigned reads per library. Entries with ≥ 10 counts in ≥ 3 libraries were retained (17,716) and tested with DESeq2 v1.50.2, blocking on replicate to account for two experimental days (design ∼ replicate + group, two-sided Wald test); dispersions were estimated across all twelve libraries of the parent experiment and the OPA-versus-vehicle contrast extracted; the six libraries analyzed here are deposited in GEO and the remaining libraries will be reported separately. Fold changes were shrunk with apeglm v1.32.0; P values are from the unshrunk model, Benjamini–Hochberg-adjusted, and genes called differentially expressed at adjusted P < 0.05 and |log₂ fold change| > 1. Repeated RefSeq symbols were collapsed to the highest-expressed entry, and ten OPA-only entries excluded as artifacts, leaving 15,937 symbols tested. For display only (Figure 3A, 3C), counts were variance-stabilized and the replicate effect removed (limma:removeBatchEffect); principal component analysis used the 500 most variable genes. For enrichment, genes were ranked by the DESeq2 Wald statistic and tested against MSigDB Hallmark (v2025.1.Hs) with fgsea v1.36.2 (sets of 10–500 genes), Benjamini–Hochberg-adjusted across the 50 sets.

### Label-free proteomics

NB cells were treated with OPA 40 μM for 24 or 48 hours. Total cell lysates were prepared in 1x RIPA buffer with 2x proteinase inhibitor cocktail tablets (11836170001 Roche; Indianapolis, IN). Lysates were nuclease treated and cleared by centrifugation. Protein concentrations were determined by BCA assay. 50 µg of total protein were used for label-free quantitative mass spectrometry. Proteomic analyses were conducted at the Penn State College of Medicine Mass Spectrometry and Proteomics Core (RRID:SCR_017831).

Protein samples (∼1 µg total protein per sample) were processed using the single-pot solid-phase-enhanced sample preparation (SP3) method with MagReSyn Hydroxyl beads (ReSyn Biosciences). Beads were equilibrated to room temperature for 30 min, washed twice with water, and resuspended to a final concentration of 10 µg/µL. Protein samples were resuspended in 47.5 µL water and reduced with tris(2-carboxyethyl) phosphine (TCEP; 5 mM final concentration) and alkylated with 10mM CAA for 30 min at 60°C. SP3 beads (100 µg; 10 µL) were added and proteins were bound by adjusting the acetonitrile concentration to 70% (v/v) followed by mixing at 1000 rpm for 10 min at room temperature. Beads were separated using a magnetic rack and washed twice with 200 µL acetonitrile to remove contaminants. Bound proteins were digested overnight at 37°C using a Trypsin/Lys-C mixture at an enzyme-to-protein ratio of 1:25 (w/w). Peptides were recovered from the beads and two subsequent washes with 1% formic acid were pooled with the digest.

Peptides were desalted using SDB-RPS StageTips (wash 100uL each of 0.2% formic acid, 0.2% formic acid and 95% ethyl acetate) and the peptides eluted in 5% ammonium hydroxide and 80% acetonitrile, concentrated by vacuum centrifugation, and reconstituted to approximately 100 ng/µL. Approximately 100 ng peptide was injected for nanoLC-MS/MS analysis using a NanoElute 2 system (Bruker Daltonics) coupled to a timsTOF Flex mass spectrometer (Bruker Daltonics). Peptides were separated by reverse-phase chromatography using a 20 min gradient from 1% to 80% solvent B (0.1% formic acid in acetonitrile), where solvent A consisted of 0.1% formic acid in water.

Mass spectrometric data were acquired in DIA-PASEF mode. DIA-PASEF data were acquired with a 100 ms TIMS accumulation/ramp time. The dia-PASEF method consisted of one full TIMS-MS survey scan followed by 16 dia-PASEF scans covering the peptide precursor region in m/z and ion-mobility space, resulting in a cycle time of approximately 1.7 s. Ion mobility separation was performed using the standard Bruker/Mann laboratory dia-PASEF scheme optimized for complex human proteome samples. Raw data files were processed with DIA-NN version 2.6 using a human spectral library for peptide identification and protein quantification. Precursor and protein identifications were filtered using a 1% false discovery rate (FDR). Protein-group intensities from a DIA-NN matrix were log₂-transformed (vehicle, or 40 µM OPA for 24 or 48 h; n = 3 per group) and tested by one-way ANOVA per protein; pairwise contrasts used Welch’s two-sided t test with Benjamini–Hochberg adjustment within each contrast, and proteins were called changed at FDR < 0.05. Protein groups were mapped to gene symbols for comparison with the RNA-seq data.

### Toxicity assessment

We have previously shown that OPA has excellent bioavailability when administered to animals by oral gavage^12,13^, and this route has been used in many *in vivo* studies demonstrating efficacy at doses of 50 – 100 mg/kg/day. Therefore, male C57/BL6 mice (9 weeks of age) were assigned into 4 treatment groups of 5 or 6 animals per group (Vehicle, OPA, OXA+DOX and OPA+OXA+DOX). All mice were weighed at the start and weekly throughout the study. Mice were treated as follows: Group 1 - Vehicle (0.375% Tween 80 in PBS) by oral gavage; Group 2 - OPA (100 mg/kg in Vehicle) by oral gavage, 5 times per week, for the duration of the study; Group 3 - OXA+DOX (both 2.5 mg/kg by intraperitoneal injection in sterile water on Week 1 and then escalated to 5.0 mg/kg (for both drugs) once per week for Weeks 2-6; and Group 4 - OPA+OXA+DOX as with Groups 2 and 3. All received oral and *i.p.* dosing of Vehicle if they were not in a respective drug treatment group. Toxicity of the treatments was assessed by careful observation of the mice for signs of distress, including behavioral changes, respiratory difficulties, gastrointestinal distress, evidence of spastic paralysis, convulsion, or blindness. No mice displayed any of these abnormalities. All mice were euthanized by CO_2_ asphyxiation and cervical dislocation on Day 39, blood was immediately collected by cardiac puncture and analyzed with a Vetscan HM5.

### *In vivo* tumor growth assays

Animal studies were conducted in accordance with the Guide for the Care and Use of Laboratory Animals by the U.S. National Institutes of Health with oversight from the Penn State College of Medicine IACUC (PROTO202302558). Because the immune status of the host can affect tumor growth and response to therapy, the tumor model utilizes immunocompetent mice injected with syngeneic NB cells. Specifically, male C57BL/6 mice (9 weeks of age) were injected subcutaneously with 10^6^ 9464D M2 cells suspended in Geltrex : PBS (1:1) into the right hind flank^29^. When tumors reached >100 mm^3^, mice were assigned into the following treatment groups: Group 1 - Vehicle (0.375% Tween 80 in PBS) by oral gavage; Group 2 - OPA (100 mg/kg in Vehicle) by oral gavage, 5 times per week, for the duration of the study; Group 3 - OXA+DOX (both 2.5 mg/kg by intraperitoneal injection in sterile water once per week; and Group 4 - OPA+OXA+DOX as with Groups 2 and 3. For each mouse, body weight and tumor size were measured twice per week, and tumor volumes were calculated by using the following formula: volume = 1/2 × length × width^2^. Mice were euthanized by CO_2_ asphyxiation and cervical dislocation at the following times: Experiment 1 - Day 30, which was when the first mice in Group 1 (Vehicle) bore a tumor > 3,000 mm^3^; Experiment 2 - each individual mouse was sacrificed when its tumor volume reached ≥ 3,000 mm^3^ to provide Kaplan-Meier analyses and Experiment 3 - Day 7 all mice in all groups were euthanized after 1 cycle of treatment for IHC analyses.

### Statistics

Data bars in the Figures represent the Mean ± SEM of the treatment groups calculated with GraphPad Prism [11.1.0 (224)]. Tumor growth was analyzed on the log scale. For each mouse the specific growth rate (day*−*1) was estimated as the slope of log tumor volume on days from the first dose; treatment effects are reported as ratios of group geometric-mean growth rates, with 95% confidence intervals, from a linear model of the log rates (one model per experiment, and a pooled model with experiment as a factor and experiment-specific variances). Growth comparisons against Vehicle were Dunnett-adjusted; the combination-versus-each-single-agent claim requires both comparisons to hold and is reported unadjusted (intersection–union test). The OPA *×* OXA + DOX interaction was tested on the same scale (null hypothesis: the combination’s growth-rate ratio equals the product of the two single-agent ratios). Time from the first dose to the humane endpoint was analyzed by the Kaplan–Meier method and compared between groups with the log-rank test, with exact permutation *p*-values because of the small groups, and with Cox proportional-hazards models for hazard ratios. Analyses used R 4.5.2 (nlme, emmeans, survival, DESeq2, apeglm, fgsea, limma). For the sequencing and proteomics experiments, sample size was not predetermined, no data were excluded beyond the filtering described above, and experiments were neither randomized nor blinded. RNA–protein correlation used two-sided Pearson and Spearman tests on all genes quantified in both datasets; directional concordance was assessed on the subset significant in both. Differences are considered statistically significant when p < 0.05.

### Immunohistochemistry

Mice bearing 9464D M2 tumors were euthanized on Day 7 after 1 cycle of treatment. Tumor tissues were harvested, fixed in 4% PFA, dehydrated and embedded into paraffin blocks sectioning at 10 µm on a microtome. Sections were first treated with 3% H₂O₂ for 20 minutes, followed by citrate or Tris–EDTA buffers according to the antibody datasheets. After blocking with either horse or goat serum (Vector S-2000-20, S-1000-20), sections were then incubated with primary antibodies anti-Caspase-3 (1:200, Cell Signaling Technology #9662) or anti-Ki67 (Cell Signaling 1:200, Technology #12202) or anti CD68 (1:200, Cell Signaling Technology #97778) for 1 hour at room temperature in antibody dilution buffer (Cell Signaling Technology #12202). Following two washes in TBS, ready-to-use HRP-conjugated secondary antibodies were applied (ImmPRESS^TM^ HRP reagent kits, Vector MP-7601-15). After that, sections were washed twice in TBS, and ImmPACT™ DAB (Vector Laboratories, SK-4103-100) was used to detect immunolabelling. Sections were counterstained with hematoxylin, dehydrated, cleared in xylene and mounted in styrene/plasticizer/xylene. Multiple image fields were collected for each section. QuPath-0.7.0 was used to quantify the positive cell percentage of 10x IHC images^30^. One-way analysis of variance with Tukey’s honestly significant difference post-hoc test for multiple comparisons was performed after quantitation.

## RESULTS

### OPA reduces cell viability of NB cell lines at therapeutically relevant concentrations *in vitro*

Previous studies have demonstrated that OPA induces cell death of HRNB cell lines irrespective of their MYCN status as a single agent^12,13^. We tested OPA against a panel of human NB cell lines with amplification of MYCN. As shown in Figure 1A, human SK-N-DZ (DZ) and SK-N-BE2(c) (BE2c) cells are MYCN amplified with significantly higher levels of basal N-Myc expression observed in BE2c cells relative to DZ cells. Significantly higher levels of both Anaplastic Lymphoma Kinase (ALK), a transcriptional target of N-Myc in NB cells, and SphK2 were reciprocally observed in DZ cells relative to BE2c cells (p <0.05).

**Figure 1.**
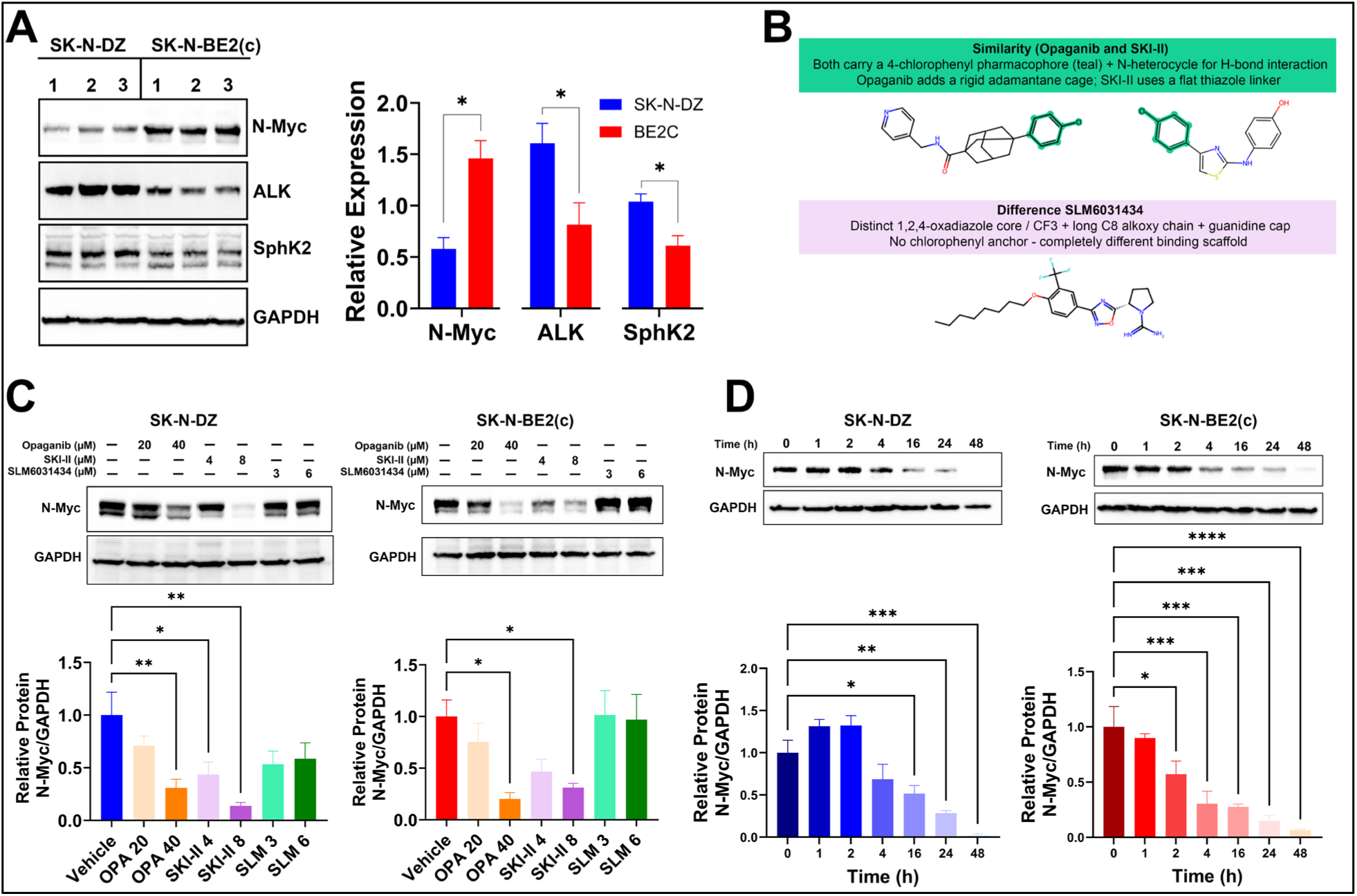
Opaganib and structurally related SphK inhibitors reduce N-Myc expression in MYCN amplified NB cell lines. **A.** Basal expression levels of N-Myc, ALK and SphK2 proteins in SK-N-DZ and SK-N-BE2(c) MYCN amplified NB cell lines. Independent, unpaired student’s T-Test * = p <0.05. **B.** Chemical structures of opaganib, the structurally related SphK inhibitor, SKI-II and the non-related SphK2 inhibitor SLM6031434. **C.** Effects of SphK inhibitor treatment on N-Myc expression in DZ (left; * = p <0.05, ** = p <0.01) and BE2c (right; * = p <0.05) after 24h treatment (values in the x axis are µM). Quantification was performed by densitometric analysis of three individual experiments (n=3). Expressed as Mean ± SEM. **D.** Time course (hours) of N-Myc depletion in DZ (left; * = p <0.05, ** = p <0.01, *** = p <0.001) and BE2c (right; * = p <0.05, *** = p <0.001, **** = p <0.0001) cells treated with 40 µM OPA. Quantification was performed by densitometric analysis of three individual experiments (n=3). Expressed as Mean ± SEM.

### OPA selectively reduces N-Myc protein expression

We have previously demonstrated that OPA reduced the expression of N-Myc in Neuro-2a mouse neuroblastoma cells after 24 h of treatment^13^. We next determined the effects of OPA, the structurally related non-selective SphK1 and SphK2 inhibitor SKI-II^27^ and another small molecule SphK2-selective inhibitor with a distinct chemical structure, SLM6031434^31^ (Figure 1B) on cell viability and expression of N-Myc protein in BE2c and DZ cell lines. As summarized in Table 1, all three SphK inhibitors reduced cell viability of both cell lines tested. The IC_50s_ of SKI-II and SLM6031434 were higher in BE2c cells compared to DZ cells, however the IC_50_ of OPA was similar in both cell lines.

**Table 1:** IC50 values for SphK inhibitors in HRNB cell lines

| Cell Line | SLM6031434 | SKI-II | opaganib |
|---|---|---|---|
| **BE2c** | 6.3 ± 0.5 µM | 7.4 ± 0.8 µM | 36.1 ± 3.3 µM |
| **SK-N-DZ** | 2.1 ± 0.1 µM | 1.3 ± 0.1 µM | 35.7 ± 3.6 µM |

As reported previously, near its IC_50_ value, OPA significantly reduces N-Myc expression in both MYCN-amplified cell lines after treatment for 24 h (Figure 1C; DZ, * = p <0.05, and BE2c, * = p <0.05). Similarly, SKI-II, significantly reduced N-Myc expression at concentrations near its IC_50_ value in both cell lines (Figure 1C; DZ, ** = p <0.01 and BE2c, * = p <0.05). The structurally unrelated SphK2 inhibitor, SLM6031434, did not affect the overall expression level of N-Myc during the treatment period (Figure 1C). All three of these SphK inhibitors bind to the Sph binding site within SphK1 and/or SphK2^32,33^.

We next examined the dynamics of the effects of OPA on N-Myc expression in BE2c and DZ cell lines. We treated cells with OPA and examined its effect on N-Myc expression over a 48 h time course. As shown in Figure 1D, N-Myc expression was significantly reduced by OPA treatment after 16 h in DZ cells and after 2 hours in BE2c cells (DZ; * = p <0.05, ** = p <0.01, *** = p <0.001 and BE2c; * = p <0.05, *** = p <0.001, **** = p <0.0001). The rapidity of N-Myc depletion suggests that OPA may function through a direct effect on this protein rather than by alteration of expression secondary to sphingolipid changes.

### OPA directly targets N-Myc in whole live cell assays

To determine whether OPA can directly engage N-Myc, leading to its misfolding/aggregation and targeting it for degradation, we employed the CETSA assay. We have previously used this technique to demonstrate that OPA engages SphK2^28^. HRNB cells were pre-treated with the proteasome inhibitor MG-132 (10 µM) for 2 h to block N-Myc degradation in response to OPA. Cells were then treated with OPA (40 µM) for 1 h. Whole cells were collected and prepared for exposure to a thermal denaturation gradient as previously described^34,35^. The remaining soluble protein fraction at each temperature was then separated and examined by western blot analysis using N-Myc antibodies. As shown in Figure 2A, across the temperature gradient OPA reduced the levels of soluble protein as compared to vehicle treatment. In both DZ and BE2c cells, there were significant differences between vehicle and OPA treated cells at 38°C (DZ; * = p< 0.05, ** = p< 0.01) and BE2c; * = p< 0.05). Importantly, the levels of total N-Myc protein in whole cell lysates were unchanged in OPA treated cells relative to vehicle controls (Figure 2A; left two lanes). This indicates that OPA induces a conformational change that reduces the thermal stability of N-Myc at standard body temperature (∼37°C), consistent with direct target engagement, and this promotes misfolding and aggregation/precipitation of the protein.

**Figure 2.**
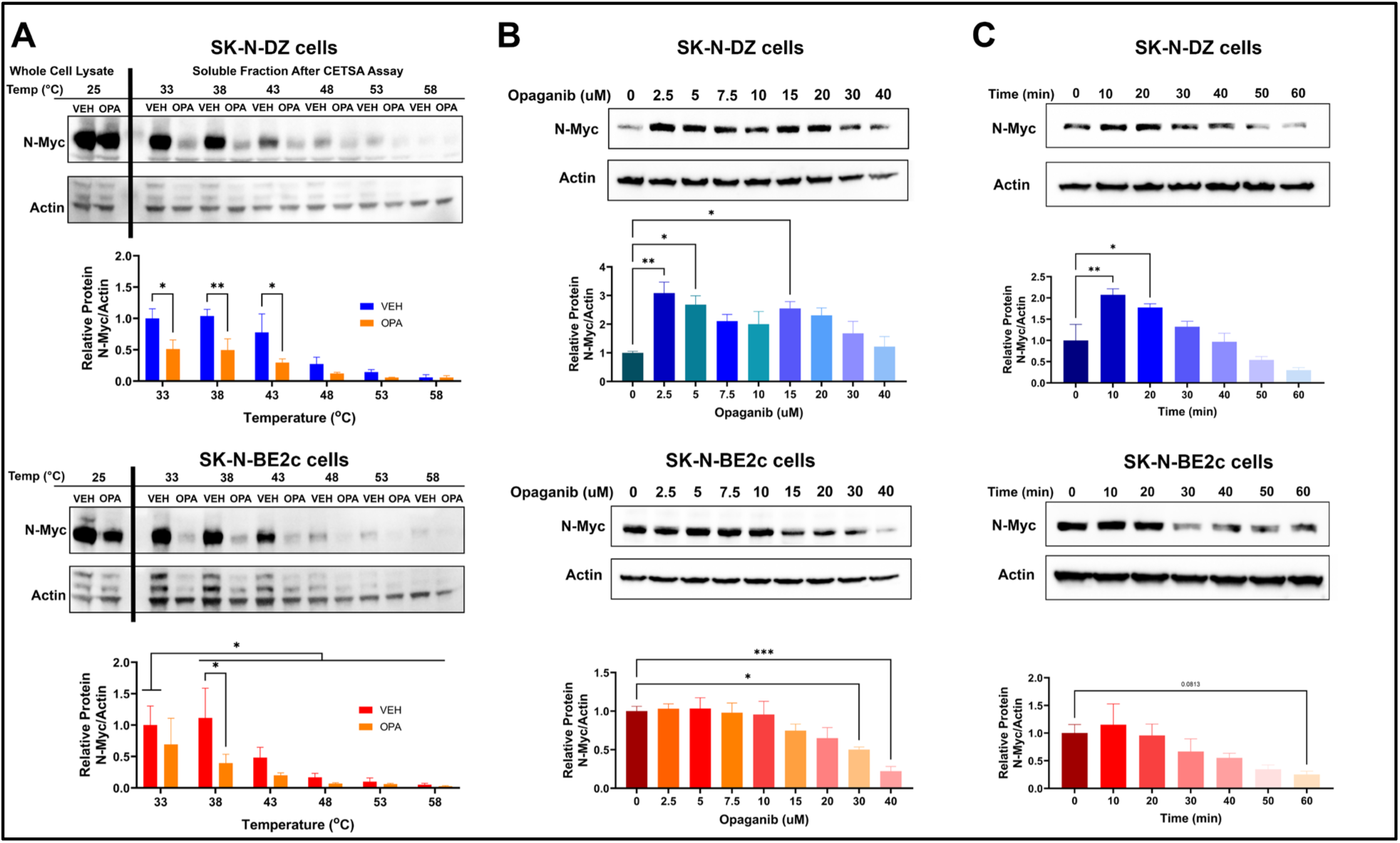
CETSA analysis of direct target engagement of N-Myc by OPA. **A.** CETSA analysis of DZ (upper panel; * = p< 0.05, ** = p< 0.01) and BE2c (lower panel; * = p< 0.05) cells pretreated with MG-132 (10µM) for 2h and OPA (40µM) for 1h. Blots were re-probed for Actin as a loading control and the relative amount of N-Myc remaining was normalized to actin for each temperature/treatment. Quantification was performed by densitometric analysis of three individual experiments (n=3). Expressed as Mean ± SEM. **B.** ITDRF analysis of DZ (upper panel; * = p< 0.05, ** = p< 0.01) and BE2c (lower panel; * = p< 0.05, *** = p< 0.001) cells treated with OPA at the indicated concentrations for 1h. CETSA was performed on each sample at 37°C. Blots were re-probed for Actin as a loading control and the relative amount of N-Myc remaining was normalized to actin for each opaganib concentration. Quantification was performed by densitometric analysis of three individual experiments (n=3). Expressed as Mean ± SEM. **C.** Time response of DZ (upper panel; * = p< 0.05, ** = p< 0.01) and BE2c (lower panel; p=0.0813) cells treated with OPA (40µM) for the indicated times. CETSA was performed on each sample at 37°C. Blots were re-probed for Actin as a loading control and the relative amount of N-Myc remaining was normalized to actin for each treatment timepoint. Quantification was performed by densitometric analysis of three individual experiments (n=3). Expressed as Mean ± SEM.

The CETSA assay can be modified to calculate an approximate IC_50_ for target engagement. In this Isothermal Dose-Response Fingerprint (ITDRF) assay, DZ and BE2c cells were treated with various concentrations of OPA and thermal denaturation was performed at one temperature (37°C) within the CETSA gradient determined in Figure 2A. In DZ cells, there was a trend toward reduction levels of soluble N-Myc protein by exposure to 30-40 μM OPA (Figure 2B). In BE2c cells, soluble N-Myc was significantly reduced by 30 and 40 μM, indicating that the IC_50_ for target engagement of N-Myc by OPA is ∼30 µM (* = p< 0.05, *** = p< 0.001). This value is consistent with the observed IC_50_ value for cell viability calculated in Table 1 above.

Lastly, we also employed the CETSA assay to determine the kinetics of N-Myc engagement by OPA. In DZ cells, N-Myc levels are initially increased, but decrease over time, while BE2c cells show an N-Myc reduction after 60 minutes (Figure 2C). Together these data indicate that OPA binds to and destabilizes N-Myc soluble protein within 1 h of exposure.

### RNA-seq and proteomic analysis of OPA treated MYCN amplified NB cell lines

We sequenced poly(A)⁺ RNA from BE2c cells treated for 24 h with 40 µM OPA or vehicle (n = 3 per group), the concentration giving maximal target engagement in the CETSA assays above. Principal component analysis showed that the treatment groups were separated (Figure 3A). Hallmark gene-set enrichment separated these changes cleanly by direction (Figure 3B). Eighteen sets reached adjusted *P* < 0.05 (six suppressed, twelve induced). Every suppressed set was a proliferation or MYC program including E2F targets [normalized enrichment score (NES) −2.50], MYC targets V1 (−2.09), G2/M checkpoint (−2.02), MYC targets V2 (−1.96), DNA repair (−1.82) and mitotic spindle (−1.56), consistent with loss of N-Myc protein. Every induced set was a stress or metabolic-adaptation program, led by the unfolded protein response (+2.14), mTORC1 signaling (+1.95), hypoxia (+1.93) and the p53 pathway (+1.73), consistent with sphingolipid-driven ER stress^11,24,29,36^. The suppressed sets also carried the largest leading edges: E2F targets alone contributed 163 leading-edge genes at adjusted *P* = 3.2 × 10⁻³⁷.

**Figure 3.**
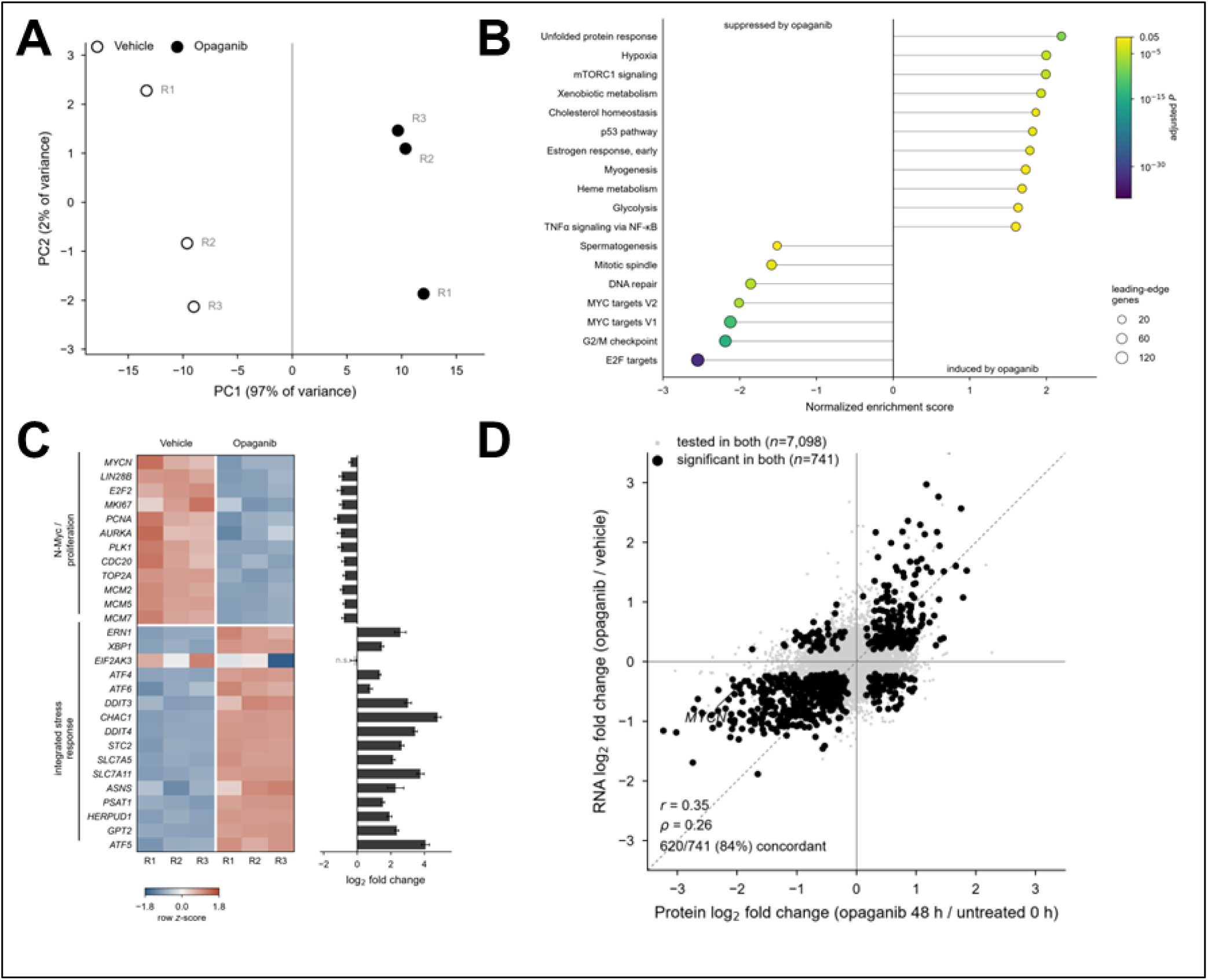
RNA-seq and proteomic analysis of opaganib treated MYCN amplified NB cell lines. **A.** Principal component analysis of the 500 most variable genes across six RNA-seq libraries (n = 3 biologically independent samples each of vehicle and 40 µM OPA, 24 h), on the variance-stabilized matrix with the replicate effect removed (display only). Each point is one library, annotated R1–R3. PC1 accounts for 95% of the variance and separates the treatment groups completely. **B.** All 18 MSigDB Hallmark sets reaching Benjamini–Hochberg-adjusted *P* < 0.05 (largest shown, 0.044); no further selection was applied. Dot position, normalized enrichment score, negative values indicating suppression; dot area, leading-edge genes; dot color, adjusted *P*. Genes were ranked by the DESeq2 Wald statistic; *n* = 3 per group. **C.** Row *z*-scores of variance-stabilized expression for the genes reported in the text, in three vehicle and three OPA libraries (40 µM, 24 h); R1–R3 are biologically independent samples. The replicate effect was removed for display only. Color encodes expression within a row, so hue is not comparable between rows. Right, apeglm-shrunk log₂ fold change; error bars, posterior s.e. *n* = 3 per group; two-sided Wald test, Benjamini–Hochberg-adjusted. All genes reach adjusted *P* < 0.05 except EIF2AK3 (grey; adjusted P = 0.29). D. Proteomics log₂ fold change (40 µM OPA, 48 h versus vehicle; n = 3 per group) against RNA-seq log₂ fold change (OPA versus vehicle, 24 h; n = 3) for the 6,949 genes quantified in both datasets. Black points, the 886 genes significant in both (protein FDR < 0.05, RNA adjusted *P* < 0.05); 721 (81%) agree in direction. Dashed line, *y* = *x*. Pearson *r* = 0.35 (two-sided *P* = 8.6 × 10⁻¹⁹⁹); Spearman *ρ* = 0.27 (two-sided *P* = 1.9 × 10⁻¹¹⁶).

OPA inverted two opposing gene programs in every replicate (Figure 3C). In 27 of 28 genes, all three vehicle replicates fell one side of the gene mean and all three OPA replicates the other; the exception, *EIF2AK3*, is also the only gene of the 28 not reaching significance. Genome-wide, 771 of 15,937 genes tested changed (561 up, 210 down) at adjusted *P* < 0.05 and |log₂ fold change| > 1 (GSE359637).

At the individual gene level (Figure 3C), the *MYCN* transcript decreased only modestly (log₂ fold change −0.42, adjusted *P* = 3.5 × 10⁻⁴), whereas the N-Myc co-regulator *LIN28B* and a panel of E2F/replication and mitotic effectors decreased approximately twofold: *PCNA* (−1.28), *E2F2* (−1.08), *PLK1* (−1.03), *AURKA* (−0.98), *MKI67* (−0.96), *LIN28B* (−0.96), *MCM2* (−0.94), *MCM7* (−0.86), *CDC20* (−0.84), *TOP2A* (−0.81) and *MCM5* (−0.80), all at adjusted *P* < 2 × 10⁻⁸. A small drop in *MYCN* mRNA alongside a large drop in its downstream program is the signature of post-translational degradation, not transcriptional silencing of the locus.

OPA induced the integrated stress response across its effector branches: *CHAC1* (+4.70), *ATF5* (+4.15), *SLC7A11* (+3.79), *DDIT4* (+3.39), *DDIT3* (+2.98), *ERN1* (+2.88), *STC2* (+2.66), *GPT2* (+2.32), *SLC7A5* (+2.11), *HERPUD1* (+1.86), *ASNS* (+1.75), *PSAT1* (+1.50), *XBP1* (+1.41), *ATF4* (+1.29) and *ATF6* (+0.71), all at adjusted *P* < 10⁻⁹. The transcript encoding PERK (*EIF2AK3*) was unchanged (−0.19, adjusted *P* = 0.29), as expected of a sensor activated post-translationally; its effectors *ATF4*, *DDIT3*, *CHAC1* and *DDIT4* were among the most strongly induced genes in the dataset.

Not every N-Myc target followed the proliferative program. *ODC1* (+0.02, adjusted *P* = 0.87) and *ALK* (−0.08, adjusted *P* = 0.69) were unchanged at 24 h. We then compared the RNA-seq fold changes with label-free quantitative proteomics of OPA-treated cells at 24 and 48 h versus vehicle (Figure 3D). Across 6,949 genes quantified in both datasets the measurements correlated positively (Pearson *r* = 0.35, two-sided *P* = 8.6 × 10⁻¹⁹⁹; Spearman *ρ* = 0.27, two-sided *P* = 1.9 × 10⁻¹¹⁶), and of the 886 genes reaching significance in both, 721 (81%) changed in the same direction. Concordance was highest among E2F targets, where 83 of the 88 genes significant in both assays (94%) were reduced in both. N-Myc protein fell progressively, from a 2.8-fold decrease at 24 h that did not reach significance (log₂ fold change −1.48, FDR = 0.17) to a significant 3.9-fold decrease at 48 h (−1.95, FDR = 0.047), against a 1.3-fold decrease in transcript. Loss of protein exceeding loss of message, and deepening with time, is what a degrader produces.

### OPA does not increase the toxicity of OXA + DOX to mice

We combined OPA with two other known ICD inducing agents that have been used previously as salvage therapies for HRNB, OXA and DOX. Therefore, a study was conducted to determine if the triple drug combination of OPA+OXA+DOX resulted in toxicity in C57/BL6 mice. The optimal therapeutic dose for OPA (100 mg/kg) was used. Commonly used therapeutic doses for OXA and DOX are approximately 5 mg/kg for each agent^37,38^. To begin the study, we employed 2.5 mg/kg. After one week, all mice maintained their starting weight and appeared healthy. Therefore, the doses of both OXA and DOX were increased to their full therapeutic doses (5.0 mg/kg for each) for 5 additional weeks. Mice in the vehicle and OPA alone groups steadily gained weight over the course of the study. Mice in the OXA+DOX group and the OPA+OXA+DOX group both gradually lost a small amount of weight over the course of the 39-day study (−11% and −13%, respectively). Importantly, the addition of OPA to OXA+DOX did not result in increased weight loss at the end of the study (Supplemental Figure 1A).

It was noted that mice treated with OXA+DOX or OPA+OXA+DOX appeared anemic by the end of the study. Therefore, blood was harvested from each mouse on Day 39 and analyzed for hematologic changes. Treatment of the mice with OPA alone did not drive cell counts out of the normal range. In contrast, treatment with OXA+DOX decreased lymphocytes and red blood cells below normal range, while neutrophil counts were elevated (Supplemental Figure 1B). The neutrophil : lymphocyte ratio, a marker for inflammatory status and adaptive immunity, was markedly elevated by OXA+DOX treatment. Interestingly, mice treated with OPA+OXA+DOX had normal values for the lymphocytes and neutrophils, while red blood cells remained at levels similar to the OXA+DOX treatment group. These protective effects of OPA resulted in attenuation of the elevated neutrophil : lymphocyte ratio caused by OXA+DOX treatment. Overall, addition of OPA to OXA+DOX did not cause increased overt toxicity and improved the hematologic status of the mice, suggesting that the 3 drugs can be safely combined.

### OPA in combination with OXA+DOX significantly reduces the growth of MYCN amplified NB and extends survival in immunocompetent mice

To determine the therapeutic potential of the addition of OPA to OXA+DOX, we subcutaneously injected the MYCN amplified 9464D (M2 subclone) mouse cell line into a syngeneic mouse host (C57BL/6J)^29^. Mice were grouped by balanced assignment and treated with OXA+DOX (2.5 mg/kg each, *i.p.* 1 x weekly), OPA (100 mg/kg, *p.o.* 5 x weekly) or their combination. As shown in Figure 4A, over the course of 28 treatment days (beginning when tumors reached 100 mm^3^) the combination of all three agents was well tolerated with less than 10% body weight loss thereby confirming the lack of toxicity seen in the previous experiment. Tumors of mice in the OPA alone and OXA+DOX groups grew at a slower rate than tumors of mice in the Vehicle group but the difference was not statistically significant (Figure 4B). Mice in the triple drug group of OPA+OXA+DOX grew at a much slower rate than the other 3 groups with tumor growth rates significantly reduced relative to vehicle (p<0.001) and to either agent alone (p<0.001 for each).

**Figure 4.**
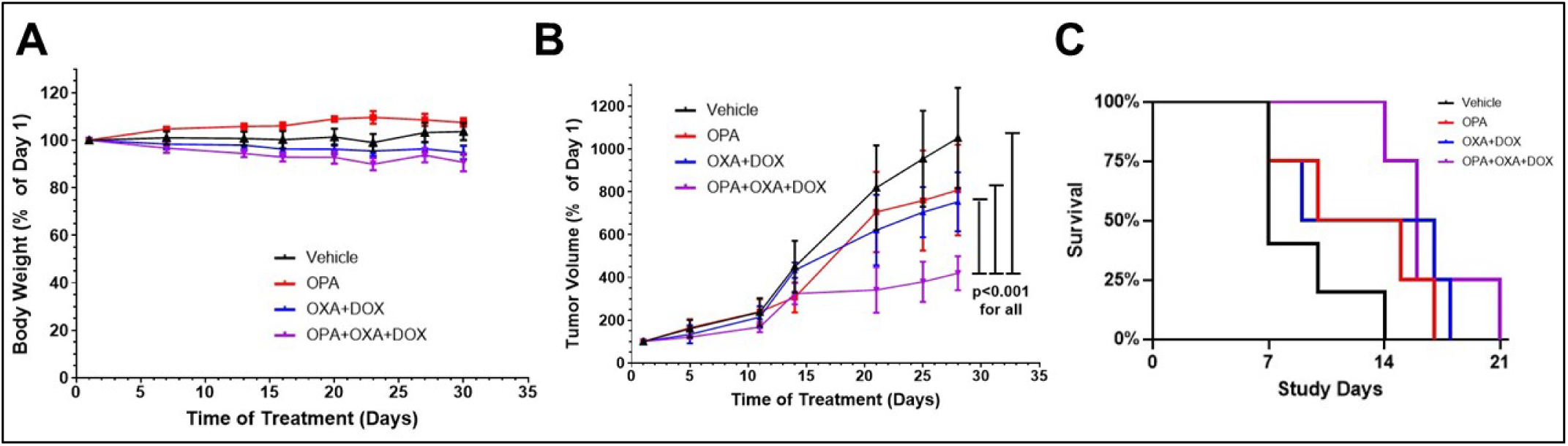
Effects of OPA and OXA+DOX on mouse body weight and 9464-D M2 NB tumor growth *in vivo*. Male C57BL/6 mice were injected subcutaneously with 9464D M2 cells suspended in Geltrex : PBS. When tumors reached >100 mm^3^, mice were assigned into the following treatment groups (n=5-7): Group 1 - Vehicle (0.375% Tween 80 in PBS) by oral gavage; Group 2 - OPA (100 mg/kg in Vehicle) by oral gavage, 5 times per week, for the duration of the study; Group 3 – OXA+DOX (both 2.5 mg/kg) by intraperitoneal injection in sterile water once per week; and Group 4 – OPA+OXA+DOX as with Groups 2 and 3. **A**. Each mouse was weighed on the indicated day, and weights were individually normalized to day for that mouse. The Mean ± SEM values for each group are plotted. **B**. Tumor dimensions were measured for each mouse on the indicated day and were individually normalized to day for that mouse. The Mean ± SEM values for each group are plotted. The tumor growth rate for the OPA+OXA+DOX group was highly significantly (p<0.001) slower than the Vehicle, OPA alone and OXA+DOX treatment groups. **C.** Neuroblastoma 9464D M2 tumors were grown to ≥150 mm3 as in the previous experiments. At that time, mice were assigned into the same four treatment groups as in **B** (n=4-5), and each mouse was euthanized when its tumor volume reached ≥3,000 mm3. Kaplan-Meier curves of the Day on which each mouse reached the humane endpoint were generated. Survival of the OPA+OXA+DOX group was significantly longer than the Vehicle group (log-rank p=0.010; hazard ratio 0.14, 95% CI 0.03-0.71).

To determine whether the slower growth translates into longer survival, a second cohort (n = 5 Vehicle, 4 per treatment group) was grouped by balanced assignment at tumor volumes ≥ 150 mm^3^ and each mouse was followed to the humane endpoint of 3,000 mm^3^. Over the first week, through Day 7 when the first mice reached the endpoint, tumors in the OPA+OXA+DOX group again grew at 0.57 times the Vehicle rate (95% CI 0.34–0.96, p = 0.035), whereas neither OPA alone nor OXA+DOX slowed growth significantly (Figure 4C). The median endpoint day was 7 for Vehicle, 12.5 for OPA, 13 for OXA+DOX and 16 for OPA+OXA+DOX (Figure 4C). The combination reduced the hazard of reaching the endpoint by 86% relative to Vehicle (HR 0.14, 95% CI 0.03–0.71; log-rank p = 0.010, exact permutation p = 0.024), while neither OPA alone nor OXA+DOX differed significantly from Vehicle (p = 0.13 and p = 0.18). Together, these studies support the superiority of the OPA+OXA+DOX regimen over OXA+DOX or OPA alone.

### OPA in combination with OXA + DOX enhances immune cell infiltration into the tumor microenvironment

To examine the mechanism for enhanced antitumor activity in the OPA+OXA+DOX treatment group, we conducted a third 9464-D M2 NB tumor growth experiment, this time delaying the initiation of treatment until tumors reached 500 mm^3^. At that time, mice were treated once with OXA+DOX (2.5 mg/kg each) and/or once daily for 5 days with OPA (100 mg/kg). All mice were euthanized on Day 8 and tumors were harvested for immunohistochemical analyses. As with the previous experiment, neither OPA alone nor OXA+DOX significantly inhibited the tumor growth rate compared with Vehicle-treated control mice (Figure 5A). Also consistent with the previous experiments, the combination of OPA+OXA+DOX slowed tumor growth relative to controls (p<0.001), OPA alone (p=0.002) or OXA+DOX (p=0.01). Pooling data from all three experiments indicated that OPA alone and OXA+DOX both approach significance in slowing tumor growth (p=0.054 and p=0.073, respectively); whereas the triple drug combination of OPA+OXA+DOX has pronounced antitumor activity (p*<*0.001), growing at 0.57 times the Vehicle rate (95% CI 0.50–0.67) and at 0.66 times the rate of either single agent alone (p*<*0.001 for each). The effect of the combination exceeded that expected from the independent effects of OPA and OXA+DOX (interaction p = 0.004).

**Figure 5.**
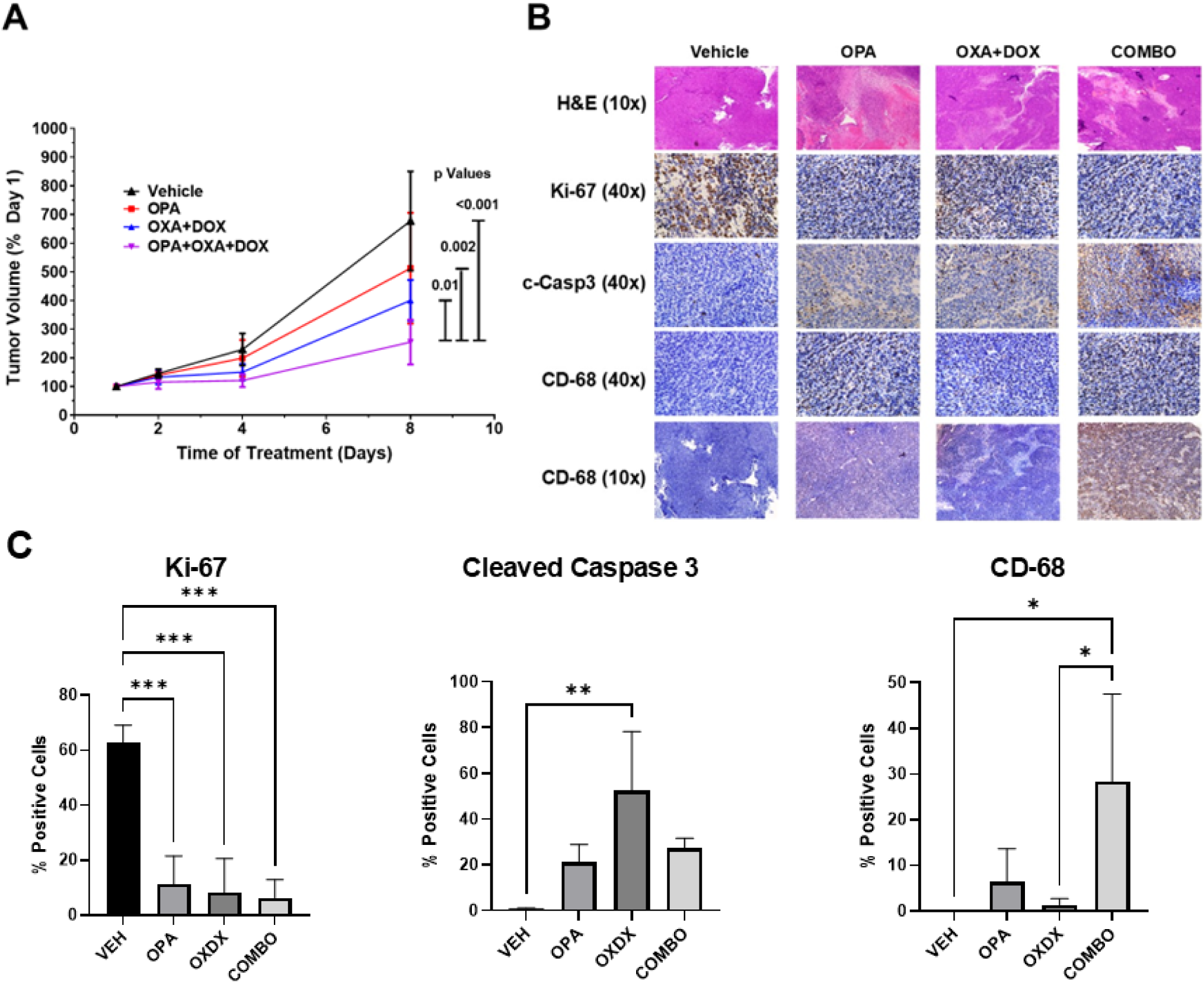
Effects of OPA and OXA+DOX on 9464-D M2 NB tumor growth and histology *in vivo*. Neuroblastoma 9464D M2 tumors were grown to >500 mm^3^. At that time, mice were assigned into the following treatment groups (n=4-5): Group 1 - Vehicle; Group 2 - OPA (100 mg/kg in Vehicle) by oral gavage daily for 5 days; Group 3 - OXA+DOX (both 2.5 mg/kg) by intraperitoneal injection in sterile water once; and Group 4 - OPA+OXA+DOX as with Groups 2 and 3. **A**. Tumor dimensions were measured for each mouse on the indicated Day and were individually normalized to Day for that mouse. The Mean ± SEM values for each group are plotted. **B**. Sections from tumors harvested from the indicated treatment groups were stained by H&E and analyzed for the indicated markers by immunohistochemistry. **C.** Quantitation of IHC staining of serial sections from 3 representative tumors. Ki-67; *** = p<0.001, Cleaved Caspase 3; ** = p<0.01 and CD-68; * = p<0.05.

Tumor sections harvested at Day 8 were stained with H&E and characterized for markers of proliferation, apoptosis and immune cell infiltration. As shown in Figure 5B and quantitated in Figure 5C, immunohistochemically stained sections showed significant reduction of proliferation (Ki-67; *** = p<0.001) in OPA alone, OXA+DOX alone and the OPA+OXA+DOX treated mice. Similarly, we observed an increase in apoptosis as measured by staining for cleaved caspase 3 which reached significance in the OXA+DOX (** = p<0.01) treated mice. Sections were also stained for the presence of macrophages (CD-68) to determine if there was immune cell infiltration into the tumors in response to drug treatment. The OPA+OXA+DOX combination showed significantly more infiltration of macrophages as compared to either OPA alone or OXA+DOX (* = p<0.05) . This is consistent with the induction of ICD by the three-agent combination and subsequent recruitment of immune cells to the tumor microenvironment.

## DISCUSSION

Despite intensive treatment, many HRNB patients face relapse or treatment resistance. Many HRNB cancers are driven by MYCN, yet there is currently no clinically approved way to directly target N-Myc. Opaganib represents an orally available molecular degrader for an IDP such as N-Myc. IDPs have historically been considered “undruggable”. Degraders overcome this barrier by inducing neomorphic interactions between the target and an E3 ubiquitin ligase without requiring defined binding pockets. Our results presented herein strongly support the hypothesis that OPA binds to and destabilizes N-Myc. Further studies are required to determine the mechanism by which N-Myc is degraded. N-Myc is canonically degraded by Cullin-RING ligases through a phosphodegron-regulated pathway^39^. It will be important to dissect the mechanism by which OPA induces N-Myc degradation and determine whether OPA bypasses the canonical regulated degradation pathway. Defining this pathway could allow for the application of the OPA mechanism to other IDP proteins/oncogenic transcription factors as has been done for VHL and Cereblon mediated degradation.

The fact that only OPA/SKI-II reduce N-Myc expression indicates that the reduction is likely related to the OPA/SKI-II chemotype rather than a property of SphK inhibition (i.e., alterations of sphingolipid metabolites). The effects of SphK inhibitors on sphingolipid metabolite levels typically reach significance after 24 to 48 h of treatment^12,13,36,40–44^. That we are seeing a reduction of N-Myc protein within 2-16 h further supports the idea that alterations to sphingolipid levels are not directly responsible for N-Myc depletion. Previous studies have indicated that OPA reduces N-Myc protein levels through proteasome-mediated degradation^24^. Based on that, it is possible that OPA indirectly targets N-Myc for proteasomal degradation by one or more of several mechanisms. It is also possible that OPA directly affects the conformational stability of N-Myc leading to its misfolding/aggregation and targeting it for degradation.

OPA is unique in that it targets N-Myc for degradation while simultaneously inducing ER stress-associated ICD through alterations to the sphingolipid metabolic pathway. OPA is an orally available sphingolipid modulator that has undergone phase 2 clinical trials in cholangiocarcinoma, multiple myeloma and prostate cancer as well as COVID-19 related pneumonia ^45–48^. In the COVID-19 studies, a 14-day treatment course demonstrated a favorable safety profile with nausea and insomnia occurring in less than 10% of patients^49^. Additionally, OPA has been safely administered to cancer patients daily for multiple cycles (up to 511 days). These data suggest that OPA could be evaluated with the existing OXA+DOX salvage therapy regimen, with the potential to enhance antitumor immune responses in NB patients.

The animal studies presented herein also indicate that a combinatorial strategy focused on induction of ICD could be of therapeutic benefit with an appropriate safety profile. Across the three mouse experiments the combination slowed tumor growth more than the independent effects of OPA and OXA+DOX suggesting convergent induction of ICD by the three agents. Next steps include investigating the alterations to the tumor microenvironment induced by the combination of OXA+DOX+OPA. Together, these studies demonstrate that N-Myc can be directly targeted, and that immunogenically “cold” tumors can potentially be made immunogenically “warm” through a targeted therapeutic strategy that can be rapidly translated into clinical use.

## ACKNOWLEDGEMENTS

This work was supported by the Beat Childhood Cancer Foundation, Team Parker for Life, Brooke’s Blossoming Hope, Ethan’s Rodeo, Choose Hope, Maxwell James Oskam Foundation and Because of Lola.

## DATA AVAILABILITY STATEMENT

Basecalled nanopore sequencing reads, the gene-level count matrix and the complete differential-expression results are available in the NCBI Gene Expression Omnibus under accession GSE 359637. Mass spectrometry proteomics data, including the DIA-NN output matrix, are available in ProteomeXchange via the PRIDE partner repository^50^ with the dataset identifier PXD088996 and 10.6019/PXD088996. Analysis code is available from the corresponding author upon request. All other data generated in this study are available within the article or from the corresponding author upon request.

## REFERENCES

1 Krystal, J. & Foster, J. H. Treatment of High-Risk Neuroblastoma. Children (Basel) 10, doi:10.3390/children10081302 (2023). PMC10453838

2 Irwin, M. S., Naranjo, A., Zhang, F. F., Cohn, S. L., London, W. B., Gastier-Foster, J. M., Ramirez, N. C., Pfau, R., Reshmi, S., Wagner, E., Nuchtern, J., Asgharzadeh, S., Shimada, H., Maris, J. M., Bagatell, R., Park, J. R. & Hogarty, M. D. Revised Neuroblastoma Risk Classification System: A Report From the Children’s Oncology Group. Journal of clinical oncology : official journal of the American Society of Clinical Oncology 39, 3229–3241, doi:10.1200/JCO.21.00278 (2021). PMC8500606

3 Schramm, J., Sholler, C., Menachery, L., Vazquez, L. & Saulnier Sholler, G. Polyamine Inhibition with DFMO: Shifting the Paradigm in Neuroblastoma Therapy. J Clin Med 14, doi:10.3390/jcm14041068 (2025). PMC11856405

4 Sun, F., Cui, L., Li, T., Chen, S., Song, J. & Li, D. Oxaliplatin induces immunogenic cells death and enhances therapeutic efficacy of checkpoint inhibitor in a model of murine lung carcinoma. Journal of receptor and signal transduction research 39, 208–214, doi:10.1080/10799893.2019.1655050 (2019).

5 Tesniere, A., Schlemmer, F., Boige, V., Kepp, O., Martins, I., Ghiringhelli, F., Aymeric, L., Michaud, M., Apetoh, L., Barault, L., Mendiboure, J., Pignon, J. P., Jooste, V., van Endert, P., Ducreux, M., Zitvogel, L., Piard, F. & Kroemer, G. Immunogenic death of colon cancer cells treated with oxaliplatin. Oncogene 29, 482–491, doi:10.1038/onc.2009.356 (2010).

6 Casares, N., Pequignot, M. O., Tesniere, A., Ghiringhelli, F., Roux, S., Chaput, N., Schmitt, E., Hamai, A., Hervas-Stubbs, S., Obeid, M., Coutant, F., Metivier, D., Pichard, E., Aucouturier, P., Pierron, G., Garrido, C., Zitvogel, L. & Kroemer, G. Caspase- dependent immunogenicity of doxorubicin-induced tumor cell death. The Journal of experimental medicine 202, 1691–1701, doi:10.1084/jem.20050915 (2005). PMC2212968

7 Kepp, O., Senovilla, L., Vitale, I., Vacchelli, E., Adjemian, S., Agostinis, P., Apetoh, L., Aranda, F., Barnaba, V., Bloy, N., Bracci, L., Breckpot, K., Brough, D., Buque, A., Castro, M. G., Cirone, M., Colombo, M. I., Cremer, I., Demaria, S., Dini, L., Eliopoulos, A. G., Faggioni, A., Formenti, S. C., Fucikova, J., Gabriele, L., Gaipl, U. S., Galon, J., Garg, A., Ghiringhelli, F., Giese, N. A., Guo, Z. S., Hemminki, A., Herrmann, M., Hodge, J. W., Holdenrieder, S., Honeychurch, J., Hu, H. M., Huang, X., Illidge, T. M., Kono, K., Korbelik, M., Krysko, D. V., Loi, S., Lowenstein, P. R., Lugli, E., Ma, Y., Madeo, F., Manfredi, A. A., Martins, I., Mavilio, D., Menger, L., Merendino, N., Michaud, M., Mignot, G., Mossman, K. L., Multhoff, G., Oehler, R., Palombo, F., Panaretakis, T., Pol, J., Proietti, E., Ricci, J. E., Riganti, C., Rovere-Querini, P., Rubartelli, A., Sistigu, A., Smyth, M. J., Sonnemann, J., Spisek, R., Stagg, J., Sukkurwala, A. Q., Tartour, E., Thorburn, A., Thorne, S. H., Vandenabeele, P., Velotti, F., Workenhe, S. T., Yang, H., Zong, W. X., Zitvogel, L., Kroemer, G. & Galluzzi, L. Consensus guidelines for the detection of immunogenic cell death. Oncoimmunology 3, e955691, doi:10.4161/21624011.2014.955691 (2014). PMC4292729

8 Galluzzi, L., Buque, A., Kepp, O., Zitvogel, L. & Kroemer, G. Immunogenic cell death in cancer and infectious disease. Nat Rev Immunol 17, 97–111, doi:10.1038/nri.2016.107 (2017).

9 Obeid, M., Tesniere, A., Ghiringhelli, F., Fimia, G. M., Apetoh, L., Perfettini, J. L., Castedo, M., Mignot, G., Panaretakis, T., Casares, N., Metivier, D., Larochette, N., van Endert, P., Ciccosanti, F., Piacentini, M., Zitvogel, L. & Kroemer, G. Calreticulin exposure dictates the immunogenicity of cancer cell death. Nature medicine 13, 54–61, doi:10.1038/nm1523 (2007).

10 Wiersma, V. R., Michalak, M., Abdullah, T. M., Bremer, E. & Eggleton, P. Mechanisms of Translocation of ER Chaperones to the Cell Surface and Immunomodulatory Roles in Cancer and Autoimmunity. Frontiers in oncology 5, 7, doi:10.3389/fonc.2015.00007 (2015). PMC4310273

11 Mascarenhas, L., Malogolowkin, M., Armenian, S. H., Sposto, R. & Venkatramani, R. A phase I study of oxaliplatin and doxorubicin in pediatric patients with relapsed or refractory extracranial non-hematopoietic solid tumors. Pediatr Blood Cancer 60, 1103–1107, doi:10.1002/pbc.24471 (2013). PMC3815656

12 Maines, L. W., Keller, S. N. & Smith, C. D. Opaganib (ABC294640) Induces Immunogenic Tumor Cell Death and Enhances Checkpoint Antibody Therapy. International journal of molecular sciences 24, doi:10.3390/ijms242316901 (2023). PMC10706694

13 Maines, L. W., Keller, S. N., Smith, R. A., Schrecengost, R. S. & Smith, C. D. Opaganib Downregulates N-Myc Expression and Suppresses In Vitro and In Vivo Growth of Neuroblastoma Cells. Cancers 16, doi:10.3390/cancers16091779 (2024). PMC11082966

14 Su, L., Tian, J., Sun, J., Han, N., Feng, L., Yu, B. & Wang, Y. Lentivirus-mediated siRNA knockdown of SPHK1 inhibits proliferation and tumorigenesis of neuroblastoma. Onco Targets Ther 11, 7187–7196, doi:10.2147/OTT.S180962 (2018). PMC6203087

15 Ren, X. & Su, C. Sphingosine kinase 1 contributes to doxorubicin resistance and glycolysis in osteosarcoma. Mol Med Rep 22, 2183–2190, doi:10.3892/mmr.2020.11295 (2020). PMC7411368

16 Rath, G., Schneider, C., Langlois, B., Sartelet, H., Morjani, H., Btaouri, H. E., Dedieu, S. & Martiny, L. De novo ceramide synthesis is responsible for the anti-tumor properties of camptothecin and doxorubicin in follicular thyroid carcinoma. The international journal of biochemistry & cell biology 41, 1165–1172, doi:10.1016/j.biocel.2008.10.021 (2009).

17 Lucci, A., Han, T. Y., Liu, Y. Y., Giuliano, A. E. & Cabot, M. C. Modification of ceramide metabolism increases cancer cell sensitivity to cytotoxics. International journal of oncology 15, 541–546, doi:10.3892/ijo.15.3.541 (1999).

18 Lucci, A., Han, T. Y., Liu, Y. Y., Giuliano, A. E. & Cabot, M. C. Multidrug resistance modulators and doxorubicin synergize to elevate ceramide levels and elicit apoptosis in drug-resistant cancer cells. Cancer 86, 300–311, doi:10.1002/(sici)1097-0142(19990715)86:2<300::aid-cncr14>3.0.co;2-h (1999).

19 Huwiler, A., Kotelevets, N., Xin, C., Pastukhov, O., Pfeilschifter, J. & Zangemeister- Wittke, U. Loss of sphingosine kinase-1 in carcinoma cells increases formation of reactive oxygen species and sensitivity to doxorubicin-induced DNA damage. Br J Pharmacol 162, 532–543, doi:10.1111/j.1476-5381.2010.01053.x (2011). PMC3031071

20 Nemoto, S., Nakamura, M., Osawa, Y., Kono, S., Itoh, Y., Okano, Y., Murate, T., Hara, A., Ueda, H., Nozawa, Y. & Banno, Y. Sphingosine kinase isoforms regulate oxaliplatin sensitivity of human colon cancer cells through ceramide accumulation and Akt activation. The Journal of biological chemistry 284, 10422–10432, doi:10.1074/jbc.M900735200 (2009). PMC2667729

21 Nduwumwami, A. J., Hengst, J. A. & Yun, J. K. Sphingosine Kinase Inhibition Enhances Dimerization of Calreticulin at the Cell Surface in Mitoxantrone-Induced Immunogenic Cell Death. J Pharmacol Exp Ther 378, 300–310, doi:10.1124/jpet.121.000629 (2021).

22 Hengst, J. A., Nduwumwami, A. J. & Yun, J. K. Regulatory Role of Sphingosine-1- Phosphate and C16:0 Ceramide, in Immunogenic Cell Death iof Colon Cancer Cells Induced by Bak/Bax-Activation. Cancers 14, 5182, 10.3390/cancers14215182 (2022).

23 Hengst, J. A., Nduwumwami, A. J., Sharma, A. & Yun, J. K. Fanning the Flames of Endoplasmic Reticulum (ER) Stress: Can Sphingolipid Metabolism Be Targeted to Enhance ER Stress-Associated Immunogenic Cell Death in Cancer? Molecular pharmacology 105, 155–165, doi:10.1124/molpharm.123.000786 (2024). PMC10877730

24 Venkata, J. K., An, N., Stuart, R., Costa, L. J., Cai, H., Coker, W., Song, J. H., Gibbs, K., Matson, T., Garrett-Mayer, E., Wan, Z., Ogretmen, B., Smith, C. & Kang, Y. Inhibition of sphingosine kinase 2 downregulates the expression of c-Myc and Mcl-1 and induces apoptosis in multiple myeloma. Blood 124, 1915–1925, doi:10.1182/blood-2014-03-559385 (2014). 4168346

25 Wallington-Beddoe, C. T., Powell, J. A., Tong, D., Pitson, S. M., Bradstock, K. F. & Bendall, L. J. Sphingosine kinase 2 promotes acute lymphoblastic leukemia by enhancing MYC expression. Cancer research 74, 2803–2815, doi:10.1158/0008-5472.CAN-13-2732 (2014).

26 Chatterjee, S., Kumar, P., Kumar, A. S., Lei, P. J., Datta, M., Zhao, Y., Ho, W. W., Talele, N. P., Andersson, P., Duquette, M., Kitahara, S., Blanc, L., Wong, S. J., Kwanten, W. J., Ebb, D. H., Yock, T. I., Dartois, V., Fukumura, D., Duda, D. G., Xu, L., Kim, H. J. & Jain, R. K. Targeting Tumor-derived Sphingosine Kinase 2 Unleashes Antitumor Immunity and Improves Survival of Mice with Group 3 Medulloblastoma. *bioRxiv*, doi:10.64898/2026.08.12.744521 (2026). PMC13640785 and SynDevRx, and received a grant from Sanofi. No reagents or funding from these organizations was used in this study.

27 French, K. J., Schrecengost, R. S., Lee, B. D., Zhuang, Y., Smith, S. N., Eberly, J. L., Yun, J. K. & Smith, C. D. Discovery and evaluation of inhibitors of human sphingosine kinase. Cancer research 63, 5962–5969, doi:https://www.ncbi.nlm.nih.gov/pubmed/14522923 (2003).

28 Hengst, J. A., Dick, T. E., Smith, C. D. & Yun, J. K. Analysis of selective target engagement by small-molecule sphingosine kinase inhibitors using the Cellular Thermal Shift Assay (CETSA). Cancer biology & therapy 21, 841–852, doi:10.1080/15384047.2020.1798696 (2020). PMC7515464

29 Dhamdhere, M. R., Spiegelman, D. V., Schneper, L., Erbe, A. K., Sondel, P. M. & Spiegelman, V. S. Generation of Novel Immunocompetent Mouse Cell Lines to Model Experimental Metastasis of High-Risk Neuroblastoma. Cancers 15, doi:10.3390/cancers15194693 (2023). PMC10571844

30 Bankhead, P., Loughrey, M. B., Fernandez, J. A., Dombrowski, Y., McArt, D. G., Dunne, P. D., McQuaid, S., Gray, R. T., Murray, L. J., Coleman, H. G., James, J. A., Salto- Tellez, M. & Hamilton, P. W. QuPath: Open source software for digital pathology image analysis. Scientific reports 7, 16878, doi:10.1038/s41598-017-17204-5 (2017). PMC5715110

31 Sibley, C. D., Morris, E. A., Kharel, Y., Brown, A. M., Huang, T., Bevan, D. R., Lynch, K. R. & Santos, W. L. Discovery of a Small Side Cavity in Sphingosine Kinase 2 that Enhances Inhibitor Potency and Selectivity. Journal of medicinal chemistry 63, 1178–1198, doi:10.1021/acs.jmedchem.9b01508 (2020). PMC8215855

32 Kharel, Y., Morris, E. A., Congdon, M. D., Thorpe, S. B., Tomsig, J. L., Santos, W. L. & Lynch, K. R. Sphingosine Kinase 2 Inhibition and Blood Sphingosine 1-Phosphate Levels. J Pharmacol Exp Ther 355, 23–31, doi:10.1124/jpet.115.225862 (2015). 4576667

33 Vettorazzi, M., Insuasty, D., Lima, S., Gutierrez, L., Nogueras, M., Marchal, A., Abonia, R., Andujar, S., Spiegel, S., Cobo, J. & Enriz, R. D. Design of new quinolin-2-one- pyrimidine hybrids as sphingosine kinases inhibitors. Bioorganic chemistry 94, 103414, doi:10.1016/j.bioorg.2019.103414 (2020). PMC6954317

34 Martinez Molina, D., Jafari, R., Ignatushchenko, M., Seki, T., Larsson, E. A., Dan, C., Sreekumar, L., Cao, Y. & Nordlund, P. Monitoring drug target engagement in cells and tissues using the cellular thermal shift assay. Science 341, 84–87, doi:10.1126/science.1233606 (2013).

35 Martinez Molina, D. & Nordlund, P. The Cellular Thermal Shift Assay: A Novel Biophysical Assay for In Situ Drug Target Engagement and Mechanistic Biomarker Studies. Annual review of pharmacology and toxicology 56, 141–161, doi:10.1146/annurev-pharmtox-010715-103715 (2016).

36 Hengst, J. A., Nduwumwami, A. J. & Yun, J. K. Regulatory Role of Sphingosine-1- Phosphate and C16:0 Ceramide, in Immunogenic Cell Death of Colon Cancer Cells Induced by Bak/Bax-Activation. Cancers 14, doi:10.3390/cancers14215182 (2022). PMC9657779

37 Fleten, K. G., Lund-Andersen, C., Waagene, S., Abrahamsen, T. W., Morch, Y., Boye, K., Torgunrud, A. & Flatmark, K. Experimental Treatment of Mucinous Peritoneal Metastases Using Patient-Derived Xenograft Models. Transl Oncol 13, 100793, doi:10.1016/j.tranon.2020.100793 (2020). PMC7243185

38 Murakami, T., DeLong, J., Eilber, F. C., Zhao, M., Zhang, Y., Zhang, N., Singh, A., Russell, T., Deng, S., Reynoso, J., Quan, C., Hiroshima, Y., Matsuyama, R., Chishima, T., Tanaka, K., Bouvet, M., Chawla, S., Endo, I. & Hoffman, R. M. Tumor-targeting Salmonella typhimurium A1-R in combination with doxorubicin eradicate soft tissue sarcoma in a patient-derived orthotopic xenograft (PDOX) model. Oncotarget 7, 12783–12790, doi:10.18632/oncotarget.7226 (2016). PMC4914321

39 Xiang, S., Chen, P., Shi, X., Cai, H., Shen, Z., Liu, L., Xu, A., Zhang, J., Zhang, X., Bing, S., Wang, J., Shao, X., Cao, J., Yang, B., He, Q. & Ying, M. Disruption of the KLHL37-N- Myc complex restores N-Myc degradation and arrests neuroblastoma growth in mouse models. The Journal of clinical investigation 135, doi:10.1172/JCI176655 (2025). PMC12259267

40 Hengst, J. A., Dick, T. E., Sharma, A., Doi, K., Hegde, S., Tan, S. F., Geffert, L. M., Fox, T. E., Sharma, A. K., Desai, D., Amin, S., Kester, M., Loughran, T. P., Paulson, R. F., Claxton, D. F., Wang, H. G. & Yun, J. K. SKI-178: A Multitargeted Inhibitor of Sphingosine Kinase and Microtubule Dynamics Demonstrating Therapeutic Efficacy in Acute Myeloid Leukemia Models. Cancer Transl Med 3, 109–121, doi:10.4103/ctm.ctm_7_17 (2017). 5590228

41 Hengst, J. A., Hegde, S., Paulson, R. F. & Yun, J. K. Development of SKI-349, a dual- targeted inhibitor of sphingosine kinase and microtubule polymerization. Bioorg Med Chem Lett 30, 127453, doi:10.1016/j.bmcl.2020.127453 (2020). PMC7541634

42 Hengst, J. A., Nduwumwami, A. J., Raup-Konsavage, W. M., Vrana, K. E. & Yun, J. K. Inhibition of Sphingosine Kinase Activity Enhances Immunogenic Cell Surface Exposure of Calreticulin Induced by the Synthetic Cannabinoid 5-epi-CP-55,940. Cannabis Cannabinoid Res 7, 637–647, doi:10.1089/can.2021.0100 (2022). PMC9587795

43 Hengst, J. A., Ruiz-Velasco, V. J., Raup-Konsavage, W. M., Vrana, K. E. & Yun, J. K. Cannabinoid-Induced Immunogenic Cell Death of Colorectal Cancer Cells Through De Novo Synthesis of Ceramide Is Partially Mediated by CB2 Receptor. Cancers 16, doi:10.3390/cancers16233973 (2024). PMC11639868

44 Hengst, J. A., Wang, X., Sk, U. H., Sharma, A. K., Amin, S. & Yun, J. K. Development of a sphingosine kinase 1 specific small-molecule inhibitor. Bioorg Med Chem Lett 20, 7498–7502, doi:10.1016/j.bmcl.2010.10.005 (2010).

45 Britten, C. D., Garrett-Mayer, E., Chin, S. H., Shirai, K., Ogretmen, B., Bentz, T. A., Brisendine, A., Anderton, K., Cusack, S. L., Maines, L. W., Zhuang, Y., Smith, C. D. & Thomas, M. B. A Phase I Study of ABC294640, a First-in-Class Sphingosine Kinase-2 Inhibitor, in Patients with Advanced Solid Tumors. Clinical cancer research : an official journal of the American Association for Cancer Research 23, 4642–4650, doi:10.1158/1078-0432.CCR-16-2363 (2017). PMC5559328

46 Winthrop, K. L., Skolnick, A. W., Rafiq, A. M., Beegle, S. H., Suszanski, J., Koehne, G., Barnett-Griness, O., Bibliowicz, A., Fathi, R., Anderson, P., Raday, G., Eagle, G., Ben- Yair, V. K., Minkowitz, H. S., Levitt, M. L. & Gordon, M. S. Opaganib in Coronavirus Disease 2019 Pneumonia: Results of a Randomized, Placebo-Controlled Phase 2a Trial. Open Forum Infect Dis 9, ofac232, doi:10.1093/ofid/ofac232 (2022). PMC9129144

47 Kang, Y., Sundaramoorthy, P., Gasparetto, C., Feinberg, D., Fan, S., Long, G., Sellars, E., Garrett, A., Tuchman, S. A., Reeves, B. N., Li, Z., Liu, B., Ogretmen, B., Maines, L., Ben-Yair, V. K., Smith, C. & Plasse, T. Phase I study of opaganib, an oral sphingosine kinase 2-specific inhibitor, in relapsed and/or refractory multiple myeloma. Ann Hematol 102, 369–383, doi:10.1007/s00277-022-05056-7 (2023).

48 Brown, J. T., Nazha, B., Ferreira, A. C., Armeson, K., Hill, E. G., Ogretmen, B., Mehrotra, S., Brisendine, A., Magrath, G., Plasse, T. F., Gourdin, T. S., Kucuk, O. & Lilly, M. Phase II Trial of Opaganib Addition in Metastatic Castration-Resistant Prostate Cancer After Disease Progression on Abiraterone or Enzalutamide. Cancer medicine 15, e71633, doi:10.1002/cam4.71633 (2026). PMC13079437

49 Smith, C. D., Maines, L. W., Keller, S. N., Katz Ben-Yair, V., Fathi, R., Plasse, T. F. & Levitt, M. L. Recent Progress in the Development of Opaganib for the Treatment of Covid-19. Drug Des Devel Ther 16, 2199–2211, doi:10.2147/DDDT.S367612 (2022). PMC9288228

50 Perez-Riverol, Y., Bandla, C., Kundu, D. J., Kamatchinathan, S., Bai, J., Hewapathirana, S., John, N. S., Prakash, A., Walzer, M., Wang, S. & Vizcaino, J. A. The PRIDE database at 20 years: 2025 update. Nucleic Acids Res 53, D543–D553, doi:10.1093/nar/gkae1011 (2025). PMC11701690

