## Supplemental Figure 1 for "Opaganib engages N-Myc in neuroblastoma and enhances immunogenic anti-tumor responses"

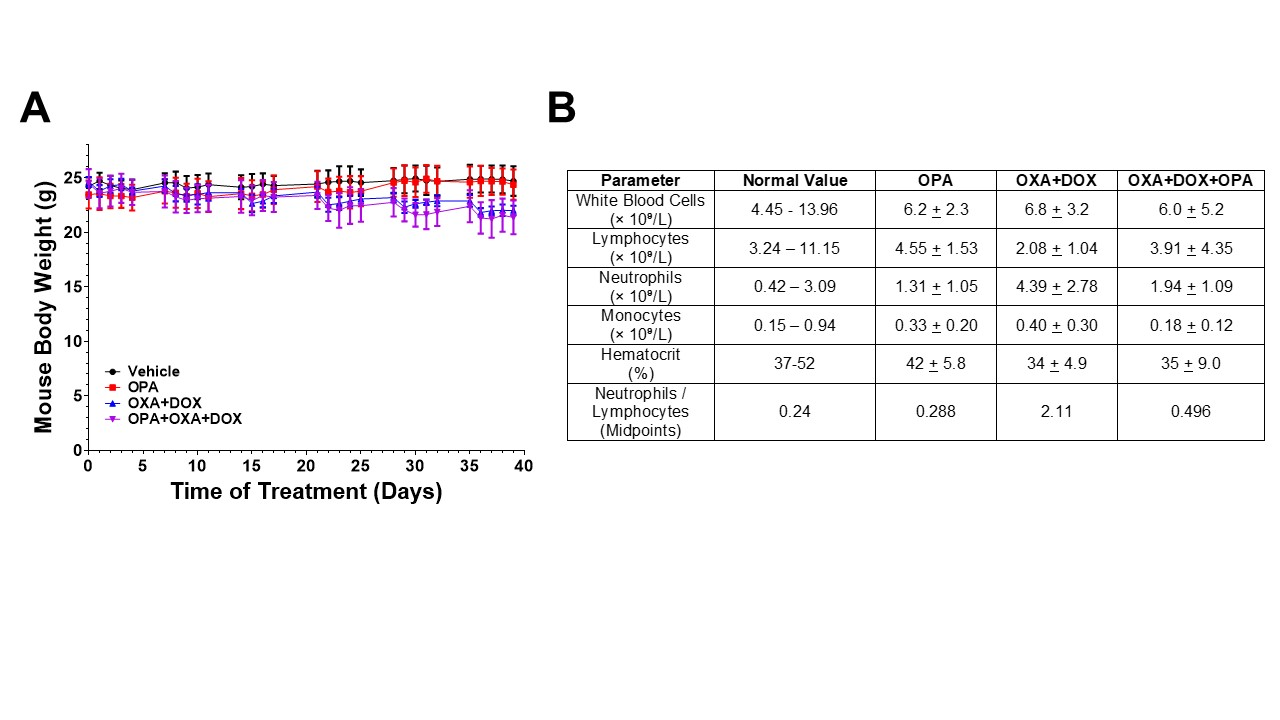

**Supplemental Figure 1. Effects of OPA and OXA+DOX on mouse body weight.** Male C57/BL6 mice were treated with OPA by oral gavage (100 mg/kg) daily 5 days/week for 6 weeks, weekly with OXA+DOX (2.5 mg/kg each Week 1 and 5.0 mg/kg each Weeks 2-6) by i.p. injection; or OPA+OXA+DOX as above (n=5-6/group). **A**. Each mouse was weighed on the indicated Day and the Mean ± SEM values for each group are plotted. **B.** Blood was harvested on Day 39 and analyzed for the indicated cells.
